# C-Terminally Truncated C19orf12 Drives Neurodegenerative Phenotypes and Apoptotic Signaling in Dominant MPAN Models

**DOI:** 10.64898/2026.12.04.769660

**Authors:** Hsin Wang, I-Shing Yu, Shi-Yin Zeng, Chin-Hsien Lin, You-Tzung Chen

**Author notes:** Correspondence: You-Tzung Chen.

## Abstract

Mitochondrial membrane protein-associated neurodegeneration (MPAN) is a subtype of neurodegeneration with brain iron accumulation (NBIA) caused by mutations in *C19orf12*. MPAN is characterized by progressive motor dysfunction, neuropsychiatric abnormalities, brain iron accumulation, and premature mortality. Although most cases follow an autosomal recessive inheritance pattern, specific C-terminally truncated C19orf12 variants have been associated with autosomal dominant MPAN. However, the mechanisms underlying dominant MPAN remain poorly understood. Here, we generated a mouse model of dominant MPAN by introducing a C-terminal truncation (ΔC) into the endogenous murine *C19orf12* ortholog. Heterozygous *C19orf12^+/ΔC^* mice exhibited emotional abnormalities as well as progressive, age-dependent motor deficits, accompanied by neuropathological alterations, including brain vacuolation, reduced numbers of tyrosine hydroxylase-positive (TH^+^) neurons, and brain iron accumulation. At the cellular level, co-expression of full-length (FL) C19orf12 with ΔC variants enhanced apoptotic responses, whereas expression of the truncated variants alone did not reduce cell viability. Furthermore, co-immunoprecipitation revealed that FL C19orf12 associates with itself and C-terminally truncated variants, with the transmembrane domain implicated in FL–FL interaction. Although the mechanism linking FL–ΔC C19orf12 co-expression to apoptosis remains unresolved, our findings suggest that dominant MPAN may involve FL-dependent cytotoxic effects rather than solely a loss of C19orf12 function. Together, this study establishes a mouse model of dominant MPAN and provides insights into the molecular mechanisms underlying C19orf12-associated neurodegeneration.

## Introduction

Mitochondrial membrane protein-associated neurodegeneration (MPAN), also classified as neurodegeneration with brain iron accumulation type 4 (NBIA4), is one of the more common subtypes of NBIA, accounting for a substantial proportion of genetically diagnosed NBIA cases ^1–6^. MPAN is caused by pathogenic variants in the *C19orf12* gene and is characterized by abnormal iron accumulation in the basal ganglia, particularly the globus pallidus and substantia nigra ^1^. Affected individuals exhibit a broad spectrum of neurological manifestations, including dystonia, parkinsonism, spasticity, cognitive impairment, optic atrophy, and retinal degeneration ^1,3^. Although MPAN was initially recognized as an autosomal recessive disorder, autosomal dominant cases have subsequently been identified ^7^. Notably, patients with autosomal dominant MPAN exhibit clinical manifestations largely overlapping with those of recessive MPAN, despite their distinct inheritance patterns ^7^.

The *C19orf12* gene, located on chromosome 19q12, encodes several protein isoforms, with the predominant isoform comprising 141 amino acids ^1,8^. C19orf12 contains a conserved hydrophobic region with glycine zipper motifs, which may facilitate homomultimerization through transmembrane helix–helix interactions ^9^. Previous studies have reported its association with mitochondria, the endoplasmic reticulum (ER), and mitochondria-associated membranes (MAMs), suggesting a potential role in communication between these organelles ^1^. Although its precise physiological function remains incompletely understood, C19orf12 has been implicated in mitochondrial function ^1,10,11^, calcium homeostasis ^9^, redox regulation ^9^, autophagy ^8,9,12,13^, ferroptosis ^10^, and lipid metabolism ^14,15^. Animal models with reduced or absent C19orf12 expression, including *Drosophila* ^16^, zebrafish ^17^, and mice ^18,13,19^, have exhibited neurological and locomotor abnormalities. More recently, studies using *C19orf12*-deficient models have implicated disruptions in tubular ER homeostasis ^18^, mitochondrial quality control ^13^, and anterograde mitochondrial transport ^19^ as potential contributors to neurodegeneration. However, most of these functional studies have focused on *C19orf12* loss of function, leaving the pathogenic consequences of dominant variants poorly understood.

While most MPAN cases follow an autosomal recessive inheritance pattern, a subset of patients harbors heterozygous nonsense or frameshift variants clustered in the final exon of *C19orf12*, resulting in autosomal dominant MPAN ^7^. These variants are predicted to escape nonsense-mediated mRNA decay (NMD), potentially allowing the production of C-terminally truncated proteins that interfere with normal cellular functions ^7^. Previous investigations using a neuroblastoma cell model carrying a heterozygous dominant *C19orf12* frameshift variant revealed impaired mitochondrial function and structure, accumulation of α-synuclein and tau, and increased susceptibility to apoptosis under mitochondrial stress ^11^. Although these findings support the pathogenicity of dominant *C19orf12* variants, how these truncated variants exert their dominant-negative or gain-of-function effects *in vivo* remains to be elucidated.

To investigate the pathogenic consequences of dominant *C19orf12* mutations in vivo, we generated a heterozygous knock-in mouse model expressing a C-terminally truncated form of the murine *C19orf12* ortholog. We characterized the behavioral and neuropathological phenotypes of these mice to determine whether the mutation recapitulates key features of MPAN. In parallel, we investigated the cellular consequences of co-expressing full-length and C-terminally truncated C19orf12 to explore potential mechanisms underlying the dominant phenotype. Our findings revealed neurological abnormalities and neuropathological alterations in the mutant mice. Furthermore, co-immunoprecipitation experiments demonstrated an association between full-length and truncated C19orf12, while their co-expression was accompanied by altered mitochondrial localization and caspase-dependent apoptosis. Together, these findings establish an experimental model of dominant MPAN and suggest that the presence of C-terminally truncated C19orf12 perturbs normal C19orf12-associated cellular processes, providing a foundation for further investigation of the molecular mechanisms underlying dominant MPAN.

## Materials and methods

### Generation of the Dominant MPAN Mouse Model

A mouse model of autosomal dominant mitochondrial membrane protein-associated neurodegeneration (MPAN) was generated on a C57BL/6 background by CRISPR/Cas9-mediated genome editing of 1600014C10Rik, the murine ortholog of human C19orf12. Briefly, Cas9 protein, a single-guide RNA (sgRNA), and a single-stranded oligodeoxynucleotide (ssODN) donor template were microinjected into the pronuclei of fertilized mouse zygotes. The sgRNA sequence was 5’-TTAGGTGCCTGGATGACGAG-3’. The ssODN donor sequence, shown in the reverse-complementary orientation relative to the coding strand, was: 5’-AAGTTCCCGATGATGGCCATGGCTTCGTTAACAAGTTTCCGCTGTTCAGCGGGGGGCAGCTCCATTAAGATCTGAGGAACGGGCTTGAACT**A**cttgtcatcgtcatccttgtaatcgatgtcatgatctttataatcaccgtcatggtctttgtagtcTCC**GGAG**GTCATCCAGGCACCTAACAGGCCCCCAACGGTCCCC-3’.

The donor template was designed to generate a C-terminally truncated C19orf12 protein consisting of the N-terminal 68 amino acids fused to an in-frame 3×FLAG epitope tag, followed by a termination codon. The lowercase nucleotides encode the 3×FLAG tag, while the bolded adenine corresponds to a C-to-T substitution on the coding strand. Additional nucleotide substitutions (bolded GGAG) were introduced to facilitate genotyping. The resulting heterozygous mice are referred to as *C19orf12^+/ΔC^* throughout this study.

### Animals and Behavioral Assessments

Heterozygous *C19orf12^+/ΔC^* mice and their wild-type littermates were subjected to behavioral assessments at 6, 12, and 18 months of age. Body weight was recorded, and neurological and behavioral functions were evaluated using a 58-item modified SHIRPA screen^20^ and a hindlimb clasping test ^21,22^. Both male and female mice were included in the behavioral cohorts. Animals were housed under standard laboratory conditions at the Taiwan Mouse Clinic or the Animal Center of the National Taiwan University College of Medicine.

The modified SHIRPA screen was performed to assess general neurological and behavioral functions ^20^. For the hindlimb clasping test, mice were suspended by the tail, and hindlimb retraction and posture were evaluated according to previously established scoring criteria ^22^. Each mouse underwent three trials on the same day, and all trials were video-recorded. The recordings were independently scored by two investigators blinded to genotype. Scores from the three trials were averaged for each mouse, and the scores assigned by the prespecified primary investigator were used for statistical analysis. The second investigator independently evaluated the recordings to confirm the consistency of the findings.

All animal experiments were conducted in accordance with protocols approved by the Institutional Animal Care and Use Committee (IACUC) of the National Taiwan University College of Medicine (approval numbers: 20220524 and 20230531).

### Histopathological Analysis, Immunohistochemistry and Prussian Blue staining

At 18–20 months of age, mice were deeply anesthetized and transcardially perfused with phosphate-buffered saline (PBS), followed by 4% paraformaldehyde (PFA). Brains were collected, post-fixed, embedded in paraffin, and sectioned coronally at a thickness of 5 μm. Hematoxylin and eosin (H&E) staining was performed to evaluate general tissue morphology and neuropathological alterations, including vacuolization and axonal spheroid-like structures. Vacuoles were manually counted in one midbrain section per mouse.

For immunohistochemical analysis, sections were stained for tyrosine hydroxylase (TH) using an anti-TH antibody (1:100; GTX634481, GeneTex) and an immunohistochemistry detection kit (E-IR-R221). TH^+^ cells were manually counted within fixed-size regions of interest (ROIs) in the substantia nigra pars compacta (SNc) and ventral tegmental area (VTA). ROIs were positioned according to anatomical landmarks to ensure consistent sampling across animals. One anatomically comparable section per mouse was analyzed.

Iron deposition was assessed using enhanced Prussian blue staining with an Iron Stain Kit (ab150674, Abcam), according to a previously described protocol ^23^. Histological images were acquired using a Zeiss microscope equipped with an ApoTome imaging system.

### Cell Culture and Transfection

HEK293T cells were maintained in Dulbecco’s modified Eagle’s medium (DMEM; Gibco) supplemented with 10% fetal bovine serum (FBS; Gibco) and antibiotic-antimycotic solution (Gibco). Cells were cultured at 37°C in a humidified atmosphere containing 5% CO₂ and routinely tested negative for mycoplasma contamination. Plasmid transfection was performed using jetPRIME transfection reagent (Polyplus) according to the manufacturer’s instructions.

### Cell Viability Assay

Cell viability was assessed using the Cell Counting Kit-8 (CCK-8; S1GNM03j30003). HEK293T cells were seeded in 96-well plates at a density of 1.6 × 10⁴ cells per well in 100 μL of culture medium. At 24 h post-transfection, 10 μL of CCK-8 reagent was added to each well containing 100 μL of culture medium. Following incubation at 37°C for 2 h, absorbance was measured at 450 nm.

For the apoptosis rescue experiment, cells were pretreated with the pan-caspase inhibitor Q-VD-OPh (HY-12305, MedChemExpress) at final concentrations of 10 or 20 μM for 1 h before transfection. The inhibitor was maintained in the culture medium throughout the 24-h post-transfection period, with DMSO serving as the vehicle control.

### Plasmid Construction

The coding sequence of human C19orf12 (ENST00000323670) was amplified from HEK293T-derived cDNA by polymerase chain reaction (PCR) using the following primers: forward, 5’-ATGACTATCATGGTGGAGGA-3’; and reverse, 5’-CTAGTCATCATACTGGATCTCGG-3’. A previously constructed pUC57-based plasmid containing a ubiquitin C (UbC) promoter and an existing transgene was used as the backbone for C19orf12 expression constructs. The original transgene was removed and replaced with the amplified C19orf12 coding sequence using the NEBuilder HiFi DNA Assembly system (New England Biolabs). Additional constructs carrying truncations, disease-associated mutations, or epitope tags were generated using the same assembly strategy with construct-specific primers to introduce the desired modifications. All plasmid constructs were verified by Sanger sequencing.

### Co-immunoprecipitation

For co-immunoprecipitation (co-IP) assays, HEK293T cells were seeded in 10-cm culture dishes and harvested 24 h after transfection. Cells were lysed in ice-cold lysis buffer prepared according to the manufacturer’s recommended formulation. Cell lysates were incubated with HA-Trap Magnetic Agarose beads (ChromoTek) for 1h, and the beads were washed according to the manufacturer’s instructions. Immunoprecipitated proteins were eluted by heating the beads in protein loading buffer for 10 min. The resulting supernatants were collected and analyzed by Western blotting.

### Western Blotting

Proteins were extracted using radioimmunoprecipitation assay (RIPA) buffer supplemented with protease inhibitors (78441, Thermo Scientific). Protein concentrations were determined using a bicinchoninic acid (BCA) protein assay kit (23225, Thermo Scientific). Protein lysates were adjusted to a concentration of 2 μg/μL, mixed with protein loading dye (A1021, ACE BIOLABS), and denatured at 95°C for 10 min.

Equal amounts of protein were separated by sodium dodecyl sulfate–polyacrylamide gel electrophoresis (SDS-PAGE) using gels consisting of a 15% resolving layer and a 5% stacking layer, prepared from EZ Gel Solution (JB02-B015M, T-Pro). The stacking gel solution was prepared by diluting the 15% stock solution threefold with distilled water. Proteins were subsequently transferred onto polyvinylidene difluoride (PVDF) membranes with pore sizes of 0.2 or 0.45 μm. Membranes were blocked and incubated with primary antibodies overnight at 4°C, followed by incubation with appropriate secondary antibodies for 1 h at room temperature.

The primary antibodies used were anti-cleaved caspase-3 (1:1,000; #9664, Cell Signaling Technology), anti-cleaved PARP (1:2,000; #5625, Cell Signaling Technology), anti-HA (1:5,000; 66006-2-Ig, Proteintech), anti-FLAG (1:5,000; 66008-4-Ig, Proteintech), and anti-GAPDH (1:5,000; sc-32233, Santa Cruz Biotechnology). Immunoreactive bands were detected using Immobilon enhanced chemiluminescence (ECL) reagent and imaged using a MultiGel-21 imaging system (TOPBIO).

Band intensities were quantified by densitometric analysis using ImageJ software. Target protein intensities were normalized to the corresponding GAPDH signals. For graphical presentation, normalized values were expressed as fold changes relative to the control group, whereas statistical analyses were performed using the GAPDH-normalized values before fold-change conversion.

### Fluorescence Microscopy and Immunofluorescence Staining

HEK293T cells were seeded in 8-well Nunc Lab-Tek II Chambered Coverglass (155409PK, Thermo Scientific) for live-cell imaging or on 12-mm glass coverslips precoated with poly-L-ornithine for fixed-cell imaging. Cells were transfected the following day and subjected to fluorescence imaging 16–24 h after transfection.

For mitochondrial labeling, cells were incubated with 100 nM MitoView Fix 640 (#70082, Biotium) for 15 min for live-cell imaging or at least 2 h before fixation for fixed-cell imaging. For immunofluorescence staining, cells were fixed with 4% paraformaldehyde (PFA), followed by blocking with 5% bovine serum albumin (BSA) in Tris-buffered saline (TBS) containing 0.1% Triton X-100 for 1 h at 37°C. Cells were incubated with primary antibodies overnight at 4°C, followed by incubation with appropriate secondary antibodies for 1 h at 37°C. Coverslips were mounted using AntiFade Mounting Medium with DAPI (HY-K1047, MedChemExpress).

The primary antibodies used were anti-HA (1:500; 26183, Invitrogen), anti-FLAG (1:500; 66008-4-Ig, Proteintech), and anti-TOMM20 (1:500; GTX636968, GeneTex). Secondary antibodies included Alexa Fluor 488-conjugated goat anti-mouse IgG (1:500, A11001, Invitrogen), Alexa Fluor 488-conjugated goat anti-rabbit IgG (1:500, A11008, Invitrogen), Alexa Fluor 594-conjugated goat anti-mouse IgG (1:500, A11005), and Alexa Fluor 594-conjugated goat anti-rabbit IgG (1:500, A11012). Fluorescence images were acquired using a Zeiss LSM 880 confocal microscope (ZEISS). Image processing and quantitative analysis were performed using ZEN software (ZEISS).

### Flow cytometry

One day after transfection, cells were harvested by trypsinization, centrifuged, and resuspended in phosphate-buffered saline (PBS). Cell suspensions were passed through a 35-μm nylon mesh filter (08-771-23, Falcon) to remove cell aggregates. Flow cytometric analysis was performed using an LSRFortessa flow cytometer (BD Biosciences). Cells were gated based on forward scatter (FSC) and side scatter (SSC) characteristics to select the cell population for further analysis. EGFP and tdTomato fluorescence signals were analyzed within the gated cell population.

### Statistical Analysis

Comparisons between two groups were performed using two-tailed Student’s t-tests. For comparisons involving more than two groups, one-way analysis of variance (ANOVA) followed by Dunnett’s multiple comparisons test was performed. All data processing and statistical analyses were conducted using R software, and data visualization was performed using the ggplot2 package. Statistical significance was defined as *p* < 0.05, with \**p* < 0.05, \*\**p* < 0.01, and \*\*\**p* < 0.001.

## RESULTS

### Generation of the Dominant MPAN Mouse Model via C-Terminally Truncated Murine *C19orf12*

The murine homolog of *C19orf12* is *1600014C10Rik*. Unlike *Drosophila* and zebrafish, which possess two and four homologs, respectively, the mouse genome contains only a single ortholog of *C19orf12* ^1,15–17^. Consequently, targeting *1600014C10Rik* in a murine model bypasses the potential for functional compensation often conferred by paralogous genes, thereby enabling a more direct assessment of the effects of *C19orf12* mutations. The protein encoded by this murine homolog exhibits a high degree of evolutionary conservation with its human counterpart; both proteins comprise 141 amino acids and share 81.6% sequence identity and 92.9% similarity (**Figure 1A**). This remarkable conservation across species underscores the fundamental biological importance of C19orf12.

**Figure 1.**
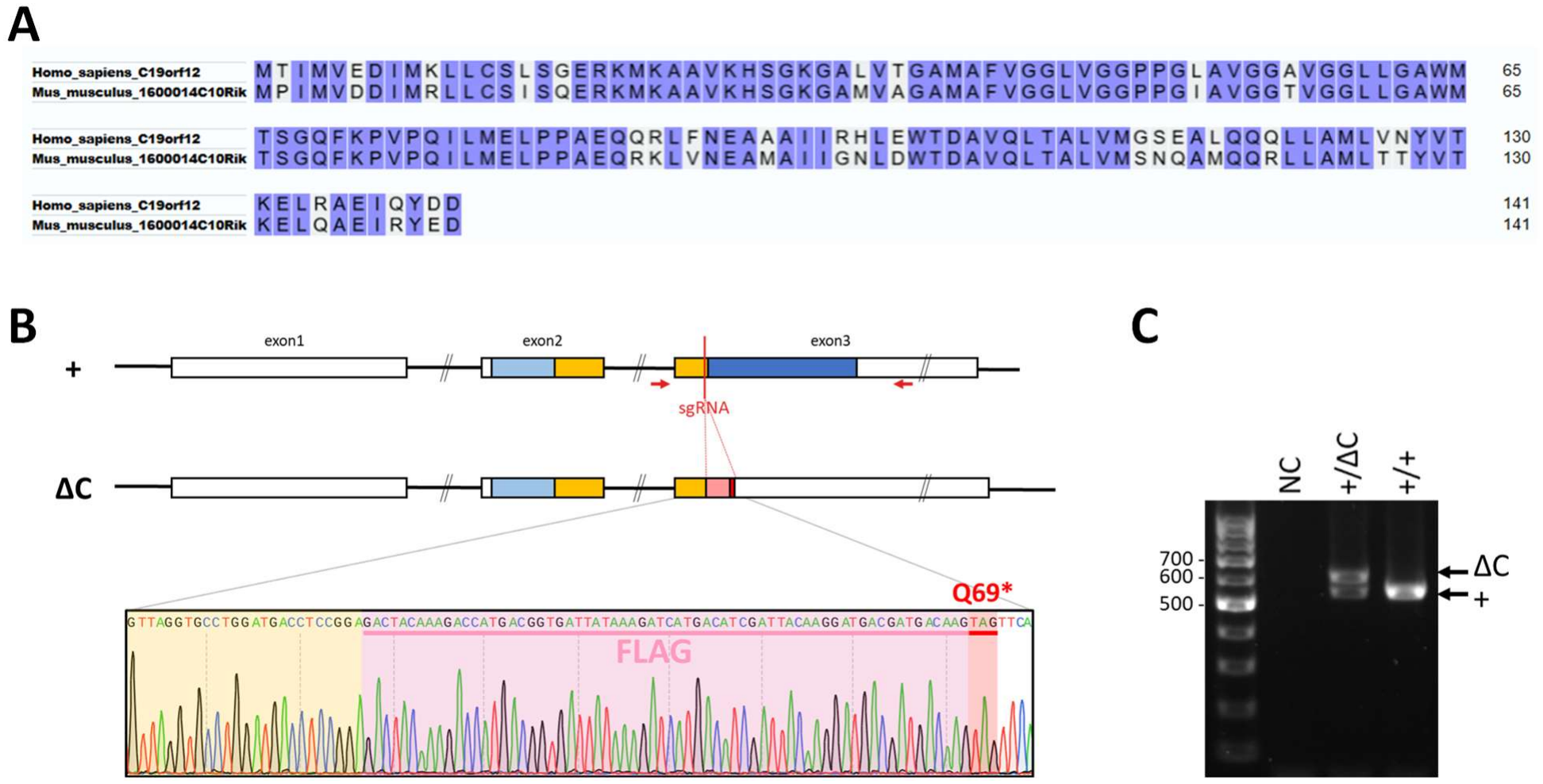
Generation of C-terminally truncated C19orf12 knock-in mice. (A) Amino acid sequence alignment of human C19orf12 and its murine ortholog, 1600014C10Rik, performed using Clustal Omega through the UniProt website. Purple shading indicates identical or similar amino acid residues. (B) Schematic representation of the CRISPR/Cas9-mediated gene-targeting strategy used to generate C-terminally truncated *C19orf12* knock-in mice by modifying the endogenous murine ortholog, *1600014C10Rik*. A 3×FLAG tag followed by a premature stop codon was introduced into the coding sequence. Sanger sequencing confirmed the targeted insertion. (C) PCR-based genotyping of wild-type (+) and knock-in (ΔC) alleles, showing representative agarose gel electrophoresis results. The expected PCR product sizes are 548 bp for the wild-type allele and 614 bp for the ΔC allele.

Clinically, patients with dominant and recessive MPAN exhibit overlapping phenotypes, although dominant MPAN has been associated with heterozygous variants encoding C-terminally truncated C19orf12 proteins ^7^. To investigate whether heterozygous C-terminal truncation of C19orf12 is sufficient to induce MPAN-related phenotypes, we generated a knock-in mouse model based on the clinically reported p.Q69* variant (corresponding to p.Q80* in the longer C19orf12 isoform). This variant was selected because it truncates C19orf12 near the C-terminal boundary of the predicted transmembrane domain and has been identified in two independent clinical cases, including one arising *de novo* ^7^.

Using CRISPR/Cas9-mediated homology-directed repair (HDR), we modified the endogenous murine *C19orf12* ortholog, *1600014C10Rik*, to encode the N-terminal 68 amino acids of C19orf12 fused to an in-frame 3×FLAG tag, followed by a premature stop codon (**Figure 1B**). Sanger sequencing confirmed the targeted insertion of the 3×FLAG sequence and the premature stop codon (**Figure 1B**). PCR-based genotyping distinguished the wild-type (+) and knock-in (ΔC) alleles, yielding products of 548 bp and 614 bp, respectively (**Figure 1C**). Heterozygous *C19orf12^+/ΔC^* mice were subsequently used to investigate the phenotypic consequences of C-terminal truncation.

### Dominant MPAN Mice Exhibit Progressive Loss of Body Weight Alongside Motor and Emotional Deficits

To evaluate whether this dominant MPAN mouse model recapitulates clinical MPAN phenotypes, including premature mortality, motor impairments, emotional deficits, and dystonia, we conducted longitudinal monitoring study. This comprehensive assessment encompassed tracking lifespan and body weight to evaluate overall physiological health, alongside executing the modified-SHIRPA and hindlimb clasping tests to screen for behavioral and motor abnormalities.

Although *C19orf12^+/ΔC^* mice did not exhibit an apparent reduction in survival compared with wild-type littermates during the 20-month observation period (**Supplementary Figure 1**), they displayed significantly reduced body weights as early as 6 months of age, with this difference persisting through 12 and 18 months (**Figure 2A**).

**Figure 2.**
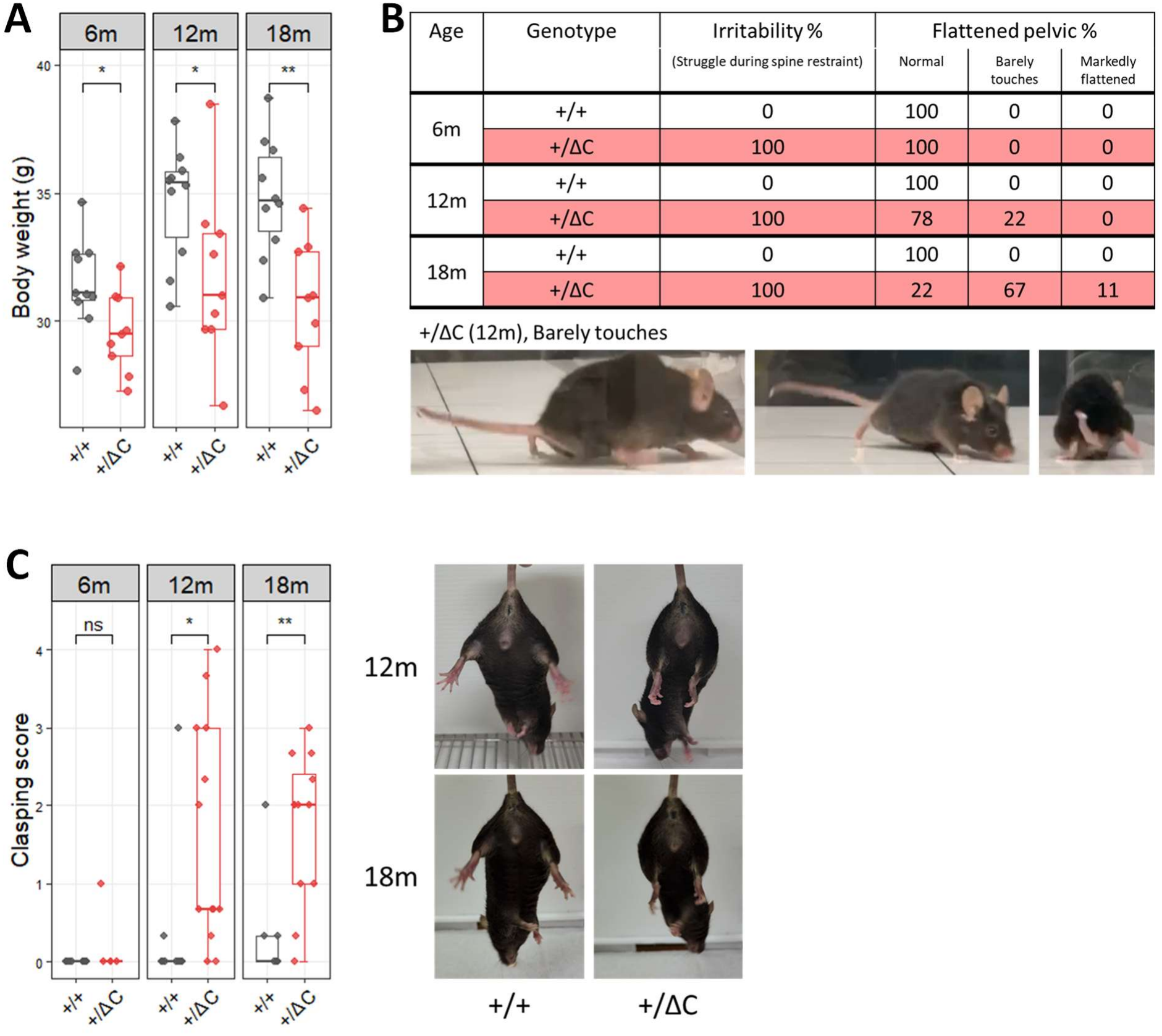
Age-dependent phenotypic abnormalities in male *C19orf12^+/ΔC^* mice. (A) Body weights of male wild-type (*C19orf12^+/+^*) and heterozygous *C19orf12^+/ΔC^* mice at 6, 12, and 18 months of age. (B) Selected findings from the modified-SHIRPA assessment, highlighting irritability-like behavior and pelvic positioning in male *C19orf12^+/ΔC^* mice. The table presents the percentage of mice exhibiting different behavioral and pelvic-position phenotypes at the indicated ages. Numbers in parentheses indicate sample sizes. Representative images illustrate the observed pelvic-position abnormalities. (C) Hindlimb clasping scores of male *C19orf12^+/+^* and *C19orf12^+/ΔC^* mice at 6, 12, and 18 months of age, with representative images illustrating hindlimb clasping phenotypes. Sample sizes (*C19orf12^+/+^, C19orf12^+/ΔC^*): (A, B) 10, 9; (C) 6m: 11, 5; 12m: 11, 13; 18m: 8, 12. Statistical comparisons between genotypes at each age were performed using two-tailed Student’s t-tests. \**p* < 0.05, \*\**p* < 0.01; ns, not significant. 6m, 6 months; 12m, 12 months; 18m, 18 months.

Neurobehavioral assessment using the modified-SHIRPA test further revealed that all *C19orf12*^+/ΔC^ mice manifested emotional irritability by 6 months of age (**Figure 2B**). Progressive motor impairment was evidenced by the emergence of pelvic sinking, which was observed in 22% of the mutant cohort at 12 months and escalated to 78% by 18 months (**Figure 2B**). Furthermore, to assess dystonia-like motor abnormalities, mice were subjected to the hindlimb clasping test. During tail suspension, mice exhibiting abnormal hindlimb clasping retract their hindlimbs toward the abdomen rather than maintaining normal hindlimb extension. The severity of this response was graded using a clasping score, with higher scores indicating more severe clasping behavior. *C19orf12^+/ΔC^* mice exhibited significantly higher clasping scores than wild-type littermates beginning at 12 months of age, indicating the onset of a progressive dystonia-like motor phenotype (**Figure 2C**).

Although female *C19orf12^+/ΔC^* mice did not exhibit the pronounced reductions in body weight observed in their male counterparts, they displayed similar behavioral abnormalities, including irritability-like behavior, pelvic sinking, and hindlimb clasping (**Supplementary Figure 2**). These findings suggest that behavioral abnormalities occur in both sexes despite sex-dependent differences in body weight.

### Heterozygous C19orf12 C-Terminal Truncation Recapitulates Key Neuropathological Features of MPAN

To investigate the neuropathological basis of the observed behavioral deficits, we performed histopathological analyses of brain sections from aged mice. Low-magnification examination revealed prominent vacuolation across the examined midbrain sections of aged *C19orf12^+/ΔC^* mice (**Figure 3A**). Quantification of vacuoles in a single midbrain section per mouse revealed significantly higher vacuole counts in *C19orf12^+/ΔC^* mice compared with age-matched *C19orf12^+/+^* littermate controls (**Figure 3B**).

**Figure 3.**
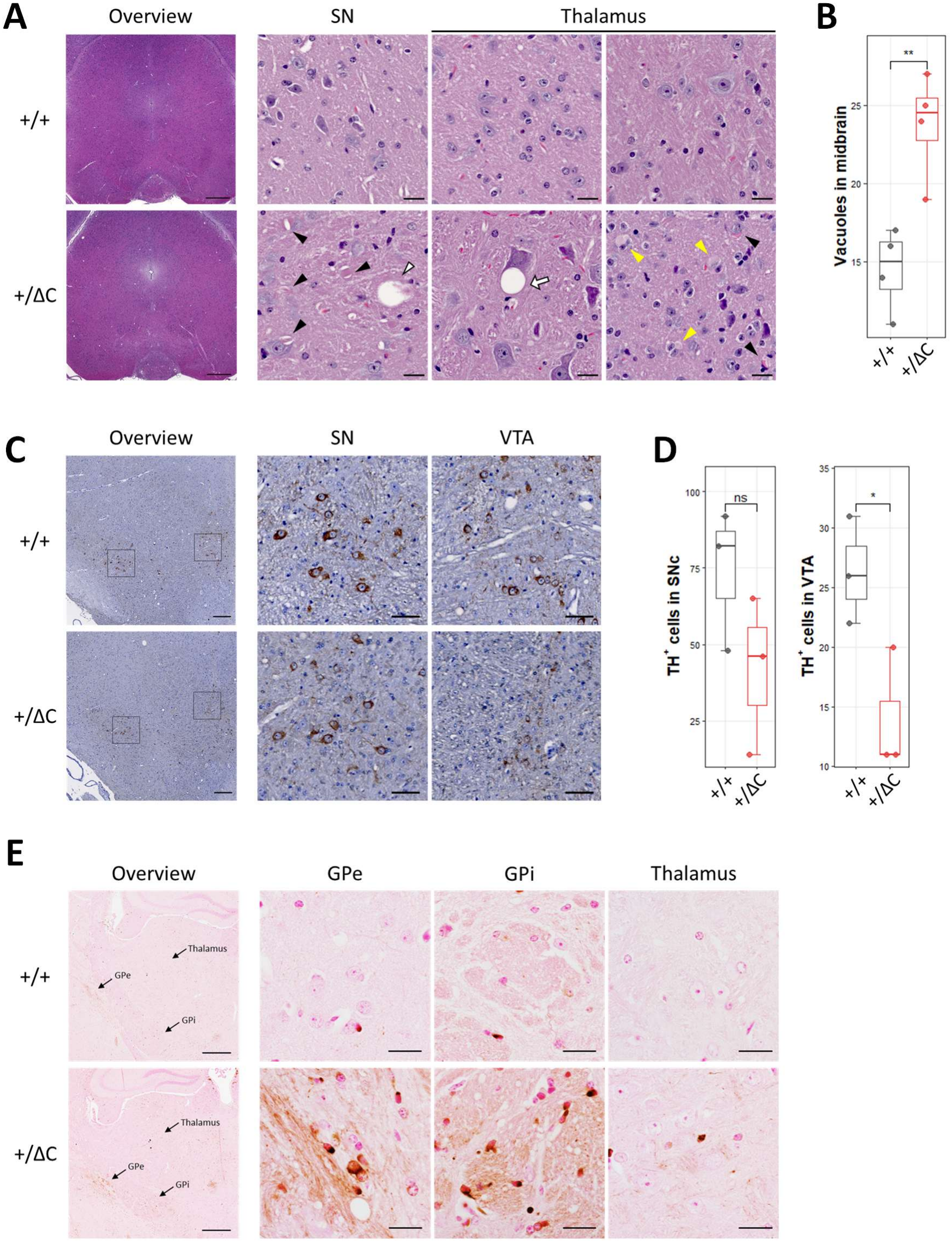
Neuropathological alterations in *C19orf12^+/ΔC^* mice. (A) Representative hematoxylin and eosin (H&E)-stained sections of the midbrain, including regions surrounding the substantia nigra (SN), from *C19orf12^+/+^* and *C19orf12^+/ΔC^* mice. Black arrowheads indicate eosinophilic axonal spheroids; white arrowheads indicate swollen axonal profiles suggestive of axonal degeneration; white arrows indicate prominent intraneuronal vacuolation; and yellow arrowheads indicate central chromatolysis. Scale bars, 500 and 20 μm. (B) Quantification of vacuoles in the midbrain (n = 4 per genotype). (C) Representative images of tyrosine hydroxylase (TH) immunohistochemical staining in the midbrain, including the substantia nigra pars compacta (SNc) and ventral tegmental area (VTA). Scale bars, 200 and 50 μm. (D) TH^+^ neurons were quantified within a fixed-area region of interest (ROI) in the VTA and SNc (n = 3 per genotype). (E) Representative images of modified Prussian blue staining with 3,3’-diaminobenzidine (DAB) enhancement to visualize iron deposition in regions surrounding the globus pallidus internus (GPi) and globus pallidus externus (GPe) in *C19orf12^+/+^* and *C19orf12^+/ΔC^* mice (n = 2 per genotype). Scale bars, 500 and 20 μm. Statistical comparisons between genotypes were performed using two-tailed Student’s t-tests. \**p* < 0.05, \*\**p* < 0.01; ns, not significant.

High-magnification H&E staining further revealed multiple histopathological abnormalities in the substantia nigra (SN) and thalamus. In the SN, eosinophilic axonal spheroids surrounded by crescent-shaped retraction spaces were observed (black arrowheads), along with swollen axonal profiles suggestive of axonal degeneration (**Figure 3A**, white arrowheads). In the thalamus, prominent intraneuronal (somatic) vacuolation was evident (**Figure 3A**. white arrows). Additionally, some neurons exhibited morphological features consistent with central chromatolysis, including central cytoplasmic pallor and eccentric displacement of the nucleus (**Figure 3A**, yellow arrowheads). Eosinophilic axonal spheroids were also observed in this region (**Figure 3A**, black arrowheads). These abnormalities were not apparent in the corresponding sections from age-matched *C19orf12^+/+^* littermate controls.

Given the clinical overlap between MPAN and Parkinson’s disease, we further examined dopaminergic neuronal populations by immunohistochemical staining for tyrosine hydroxylase (TH) (**Figure 3C**). Quantification of TH^+^ cells within fixed-area regions of interest in one section per mouse, selected based on comparable anatomical landmarks, revealed significantly lower TH+ cell counts in the ventral tegmental area (VTA) of *C19orf12^+/ΔC^* mice compared with age-matched wild-type controls (**Figure 3D**). TH^+^ cell counts in the substantia nigra pars compacta (SNc) were also lower in mutant mice, although this difference did not reach statistical significance (p = 0.18) (**Figure 3D**).

We next examined iron deposition, a hallmark neuropathological feature of MPAN, using Prussian blue staining. Iron-positive (Iron^+^) deposits were observed in several brain regions of the examined *C19orf12^+/ΔC^* mice, including the thalamus, globus pallidus externus (GPe), and globus pallidus internus (GPi), with more prominent staining than in the corresponding regions of wild-type controls (**Figure 3E**).

Collectively, these findings indicate that heterozygous C-terminal truncation of C19orf12 is associated with multiple MPAN-related neuropathological abnormalities, including midbrain vacuolation, axonal and neuronal morphological alterations, reduced TH^+^ cell counts in the sampled VTA region, and regional iron^+^ deposits.

### Co-expression of Wild-Type C19orf12 with C-Terminally Truncating Variants Induces Caspase-Dependent Apoptosis

Following the characterization of MPAN-like phenotypes in our *C19orf12^+/ΔC^* mouse model, we next investigated the molecular mechanisms underlying dominant MPAN. We first generated C19orf12 expression constructs encoding the 141-amino-acid isoform, which is widely expressed across several cell lines ^8^. The full-length (FL) C19orf12 construct was tagged with HA, whereas the FL, C-terminally truncated (ΔC), and P81Tfs*9 variants were tagged with FLAG (**Figure 4A**). Based on the predicted transmembrane region spanning amino acids 30–70, the ΔC construct was designed to retain the N-terminal 70 amino acids of C19orf12 ^9^. The P81Tfs*9 variant was identified in a patient family at National Taiwan University Hospital ^11,24^. Originally reported as P92Tfs*9 based on the longer C19orf12 isoform, this variant is referred to as P81Tfs*9 in the present study according to the 141-amino-acid isoform, which has subsequently been identified as the predominant protein isoform ^8^.

**Figure 4.**
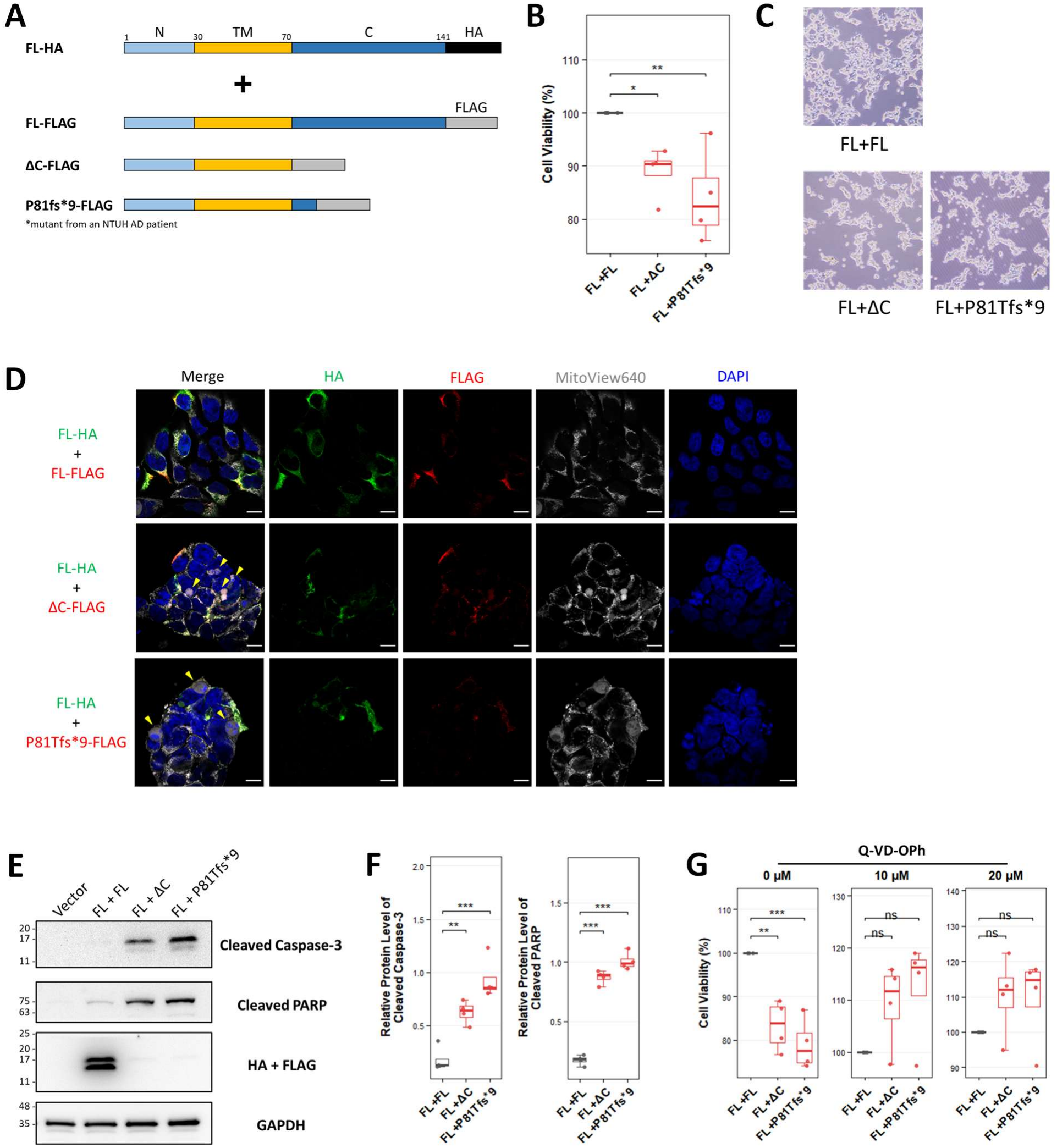
Co-expression of full-length and C-terminally truncated C19orf12 induces caspase-dependent apoptosis in HEK293T cells. (A) Schematic representation of full-length (FL) C19orf12 and its C-terminally truncated variants (ΔC and P81Tfs*9), fused to HA or FLAG tags. (B) Cell viability of HEK293T cells co-transfected with FL C19orf12 and the indicated C-terminally truncated variants, assessed using the CCK-8 assay (n = 4). (C) Representative bright-field images of HEK293T cells co-transfected with FL C19orf12 and the indicated variants. (D) Representative confocal images of HEK293T cells co-expressing HA-tagged FL C19orf12 and FLAG-tagged FL or C-terminally truncated variants. Cells were stained for HA (green), FLAG (red), mitochondria (MitoView 640, white), and nuclei (DAPI, blue). Yellow arrowheads indicate apoptotic body-like structures. (E) Representative immunoblots showing cleaved caspase-3 and cleaved PARP in HEK293T cells expressing the indicated C19orf12 constructs. (F) Quantification of cleaved caspase-3 and cleaved PARP protein levels normalized to GAPDH (n = 4). (G) Cell viability of HEK293T cells co-expressing FL C19orf12 and the indicated variants following treatment with the pan-caspase inhibitor Q-VD-OPh (0, 10, or 20 μM), assessed using the CCK-8 assay (n = 4). Statistical analyses were performed using one-way ANOVA followed by Dunnett’s multiple comparisons test. \**p* < 0.05, \*\**p* < 0.01, \*\*\**p* < 0.001; ns, not significant.

We next examined the effects of these variants on cell viability by transiently transfecting HEK293T cells with the corresponding expression constructs. Expression of individual C19orf12 constructs, including FL, ΔC, and P81Tfs*9, did not significantly affect cell viability (**Supplementary Figure 3**). In contrast, co-expression of FL-HA with either ΔC-FLAG or P81Tfs*9-FLAG significantly reduced cell viability compared with co-expression of FL-FLAG (**Figure 4B**). Consistent with these findings, microscopic examination revealed reduced cell density in cells co-expressing FL and C-terminally truncated variants (**Figure 4C**). Furthermore, these cells exhibited prominent morphological alterations, including fragmented DAPI^+^ nuclear structures accompanied by clustered MitoView 640^+^ signals, resembling apoptotic bodies (**Figure 4D**).

To determine whether the observed reduction in cell viability was associated with apoptosis, we examined the levels of cleaved caspase-3 and cleaved PARP, both of which are indicative of caspase-mediated apoptotic signaling. Western blot analysis revealed significantly increased levels of both cleaved caspase-3 and cleaved PARP in cells co-expressing FL with either ΔC or P81Tfs*9 compared with the FL+FL control (**Figure 4E and F**). These findings suggest that co-expression of FL C19orf12 with C-terminally truncated variants activates apoptotic signaling.

To further investigate whether apoptosis contributed to the reduced cell viability, we pretreated cells with Q-VD-OPh, a broad-spectrum caspase inhibitor, before transfection ^25^. Compared with the DMSO vehicle control, treatment with Q-VD-OPh at 10 or 20 μM significantly rescued cell viability in cells co-expressing FL and C-terminally truncated variants (**Figure 4G**). Together, these findings indicate that co-expression of FL C19orf12 with C-terminally truncated variants induces caspase-dependent apoptosis, contributing to the reduction in cell viability.

### C-Terminally Truncated C19orf12 Variants Retain Their Association with Full-Length C19orf12

Given the co-expression-dependent cytotoxicity observed with full-length (FL) C19orf12 and its C-terminally truncated variants, we next investigated whether these variants interact with FL C19orf12. Previous clinical studies have revealed distinct inheritance patterns associated with the location of *C19orf12* mutations. Frameshift mutations within the central region of the predicted transmembrane (TM) domain are predominantly associated with recessive MPAN, whereas truncating variants affecting the distal C-terminal region have been reported in dominant MPAN cases ^7,26^. Since C19orf12 has been proposed to form homomultimers through its TM domain ^9^, we hypothesized that C-terminally truncated variants might retain the ability to associate with wild-type C19orf12 and potentially interfere with its normal function.

To investigate the intermolecular interactions of C19orf12, we generated a series of epitope-tagged expression constructs encoding FL C19orf12, an N-terminal deletion (ΔN), a TM domain deletion (ΔTM), a C-terminal truncation (ΔC), and the patient-associated P81Tfs*9 variant (**Figure 5A**). Based on previous structural predictions, the TM domain was defined as amino acid residues 30–70, with the flanking sequences designated as the N-terminal and C-terminal regions, respectively ^9^. An HA-tagged FL construct and FLAG-tagged C19orf12 variants were used to examine their interactions. In addition, a 2A self-cleaving peptide system was incorporated into the expression constructs to enable co-expression of fluorescent reporters (tdTomato for FL-HA and EGFP for FLAG-tagged variants), providing an indirect indicator of construct expression (**Figure 5A**).

**Figure 5.**
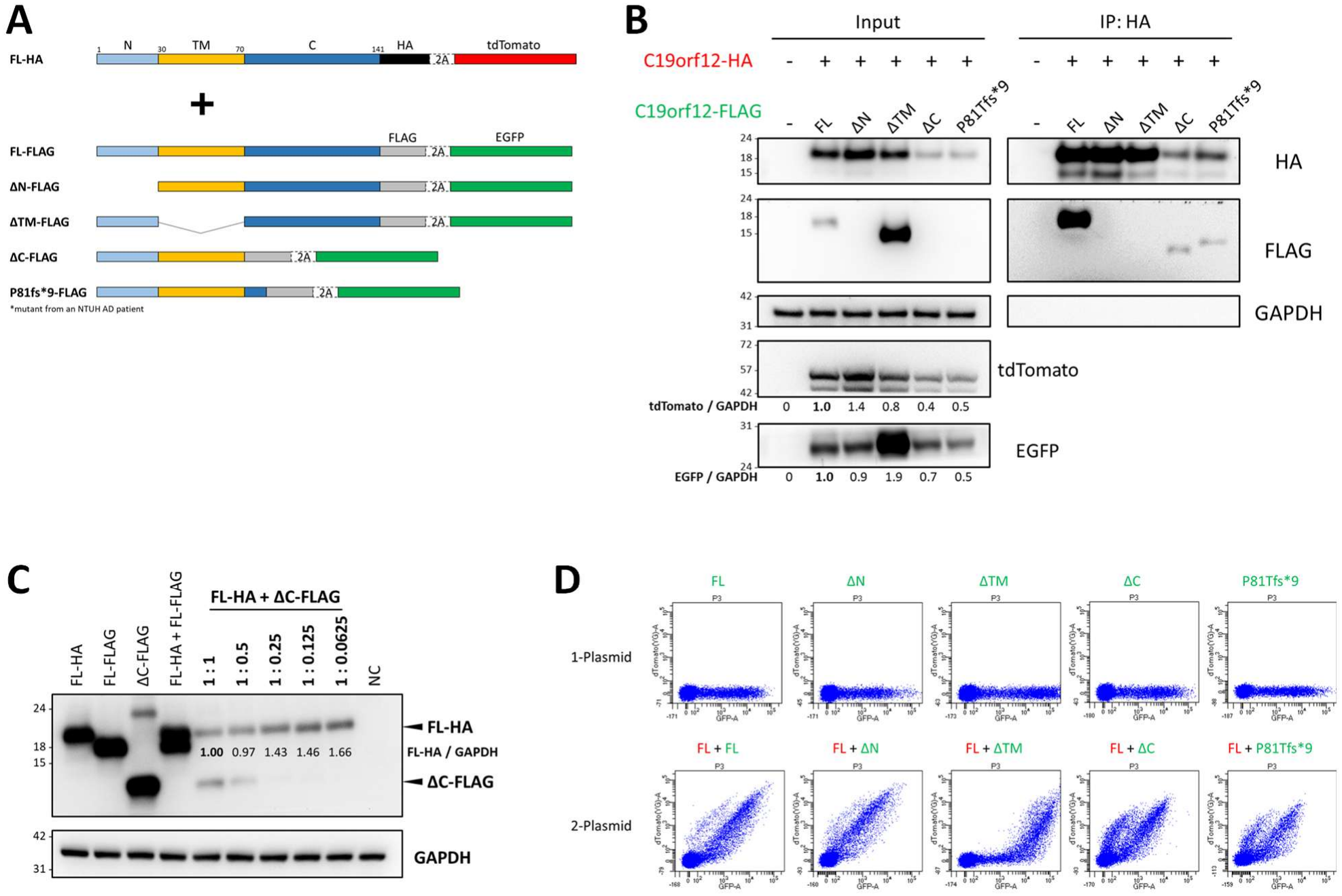
Interactions between full-length C19orf12 and its truncated variants. (A) Schematic representation of epitope-tagged C19orf12 constructs. FL, ΔN, ΔTM, and ΔC denote full-length C19orf12 and variants lacking the N-terminal, transmembrane, and C-terminal regions, respectively. P81Tfs*9 is a patient-derived frameshift variant associated with dominant MPAN ^11,24^. The fluorescent proteins tdTomato and EGFP were used as reporters for HA-tagged FL C19orf12 and FLAG-tagged C19orf12 variants, respectively, with each reporter linked to its corresponding construct via a self-cleaving 2A peptide. (B) Co-immunoprecipitation (co-IP) analysis of the interactions between HA-tagged FL C19orf12 and FLAG-tagged C19orf12 variants using anti-HA beads. Immunoblotting was performed to detect the indicated C19orf12 constructs and reporter proteins. The protein levels of tdTomato and EGFP were individually normalized to GAPDH and expressed relative to their respective levels in the FL+FL condition, which were set to 1. (C) Immunoblot analysis of FL C19orf12 protein levels following co-transfection with decreasing amounts of ΔC-FLAG plasmid while maintaining a constant amount of FL-HA plasmid. FL-HA protein levels were quantified, normalized to GAPDH, and expressed relative to the FL+ΔC (1:1) condition, which was set to 1. (D) Representative flow cytometry plots showing tdTomato and EGFP fluorescence in cells co-transfected with FL C19orf12 and the indicated variants.

We next performed co-immunoprecipitation (co-IP) assays in HEK293T cells to examine whether C19orf12 undergoes self-association and whether C-terminally truncated variants retain this interaction. FL-FLAG was co-immunoprecipitated with FL-HA, supporting the ability of C19orf12 to form protein complexes containing multiple FL molecules (**Figure 5B**). In contrast, the ΔTM variant showed no detectable association with FL-HA, suggesting that the TM domain is important for C19orf12 self-association. Interestingly, although the ΔN, ΔC, and P81Tfs*9 proteins were barely detectable in the input fractions, their corresponding EGFP reporters remained detectable. These observations indicate that the expression constructs were active despite the low abundance of the corresponding C19orf12 variants. Notably, co-expression of either ΔC or P81Tfs*9 was accompanied by a marked reduction in FL-HA protein abundance. Furthermore, both C-terminally truncated variants were detected in FL-HA immunoprecipitates, indicating that they retain the ability to associate with FL C19orf12 despite their low steady-state abundance (**Figure 5B**).

To further investigate the relationship between ΔC expression and FL protein abundance, we performed a plasmid titration experiment in which the amount of FL-HA plasmid was held constant while the amount of ΔC-FLAG plasmid was progressively reduced (Figure 5C). Western blot analysis revealed a gradual recovery of FL-HA protein abundance as the amount of ΔC-FLAG plasmid decreased, suggesting that the reduction in FL protein abundance was dependent on the amount of co-expressed ΔC. We further examined whether this reduction could be reversed by inhibiting proteasomal or lysosomal degradation. Although MG132 increased ΔC protein abundance when expressed alone, neither MG132 nor bafilomycin A1 restored FL or ΔC protein abundance in cells co-expressing FL and ΔC (**Supplementary Figure 4A**). Consistent with these findings, immunofluorescence analysis revealed reduced FL protein signals upon co-expression with P81Tfs*9, which were not visibly restored by either MG132 or bafilomycin A1 treatment (**Supplementary Figure 4B**). Together, these findings suggest that ΔC-associated FL protein reduction was not reversed by inhibition of these degradation pathways under the conditions tested.

In addition to the reduction in FL protein abundance, decreased tdTomato and EGFP reporter signals were observed in cells co-expressing FL with either ΔC or P81Tfs*9, as assessed by Western blotting and flow cytometry (**Figure 5B and D**). In contrast, expression of individual C19orf12 constructs did not produce comparable reductions in fluorescent reporter signals. These observations suggest that the reduced reporter signals were associated with co-expression of FL and C-terminally truncated variants rather than expression of the truncated variants alone. Given the co-expression-dependent cytotoxicity demonstrated in the preceding experiments, the decreases in tdTomato and EGFP signals may partly reflect reduced cell viability.

Collectively, these findings demonstrate that C-terminally truncated C19orf12 variants retain the ability to associate with FL C19orf12 and that their co-expression is accompanied by a marked reduction in FL protein abundance. These observations support a potential role for interactions between FL and C-terminally truncated C19orf12 variants in the cellular dysfunction associated with dominant MPAN.

### C-Terminally Truncated C19orf12 Variants Promote the Redistribution of Full-Length C19orf12 Toward Mitochondria

To further investigate the potential mechanisms underlying the co-expression-dependent cytotoxicity, we examined the subcellular localization of FL C19orf12 and its truncated variants. Immunofluorescence analysis revealed that FL C19orf12 exhibited a predominantly diffuse cytoplasmic distribution, with a subset of signals surrounding mitochondria (**Figure 6A**, white arrows). In contrast, the ΔTM variant displayed a diffuse cytoplasmic distribution without obvious mitochondrial association. Notably, both C-terminally truncated variants, ΔC and P81Tfs*9, exhibited prominent mitochondria-associated localization, with their signals concentrated around mitochondria (**Figure 6A**). These observations suggest that C-terminal truncation alters the subcellular distribution of C19orf12, favoring its association with mitochondria.

**Figure 6.**
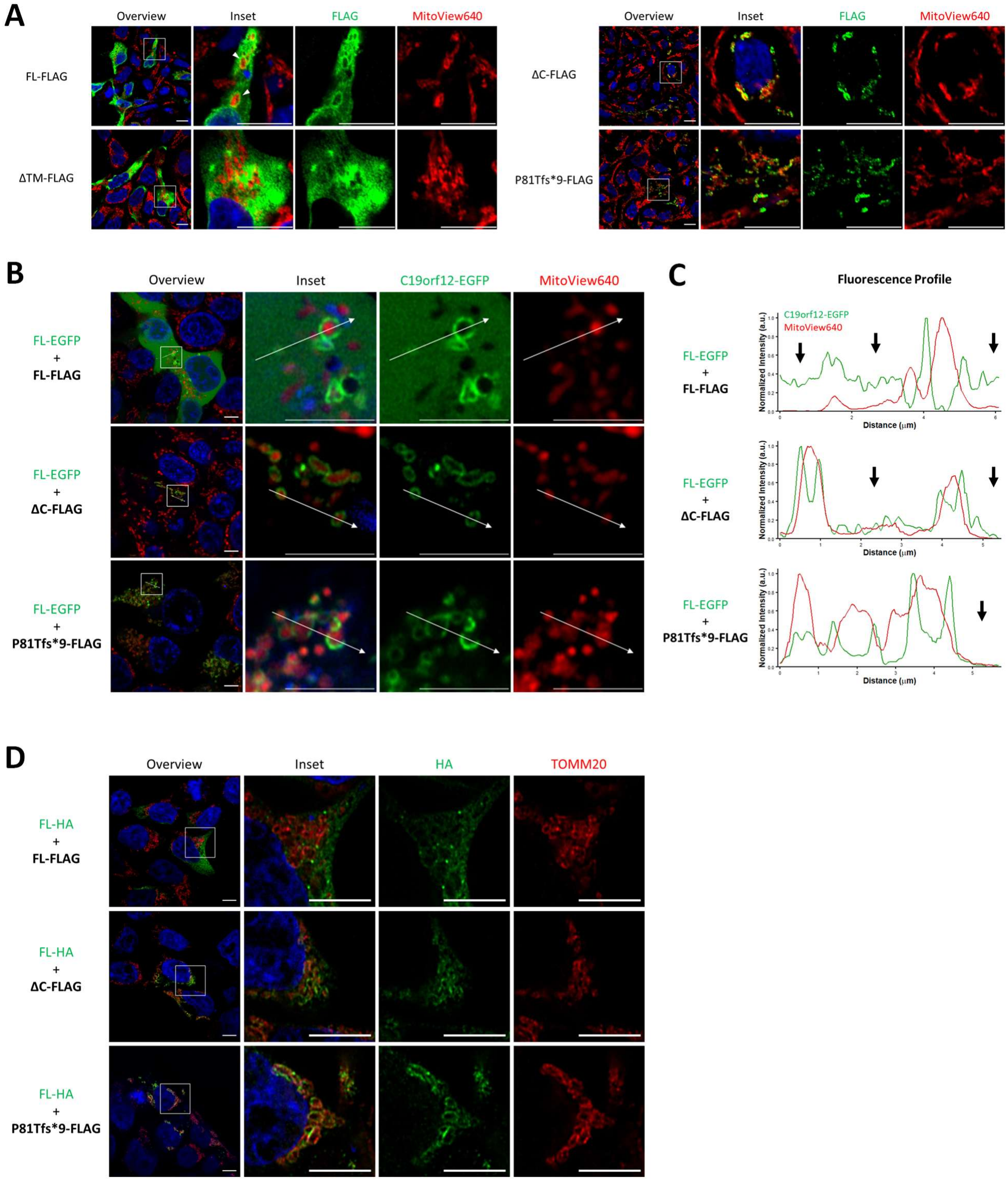
Co-expression with C-terminally truncated C19orf12 variants alters the mitochondrial localization of full-length C19orf12. (A) Representative confocal images showing the subcellular localization of FLAG-tagged C19orf12 variants. Cells were stained for FLAG (green), mitochondria (MitoView 640, red), and nuclei (DAPI, blue). White arrowheads indicate FLAG^+^ signals surrounding mitochondria. (B) Representative live-cell images showing the subcellular localization of EGFP-tagged full-length C19orf12 (FL-EGFP) co-expressed with FL-FLAG, ΔC-FLAG, or P81Tfs*9-FLAG. Mitochondria were labeled with MitoView 640 (red) (n = 2). (C) Fluorescence intensity profiles along the indicated lines in (B), showing the distribution of FL-EGFP (green) and MitoView 640 (red) signals. Fluorescence intensities were normalized to the maximum intensity of each channel (100%). (D) Representative immunofluorescence images showing the colocalization of HA-tagged FL C19orf12 (green) with the outer mitochondrial membrane marker TOMM20 (red) in cells co-expressing FL-HA with FL-FLAG, ΔC-FLAG, or P81Tfs*9-FLAG. (n = 2). Quantification of colocalization is presented in **Supplementary Figure 5A and B**.

Given that C-terminally truncated C19orf12 variants retained the ability to associate with FL C19orf12 (Figure 5B), we next investigated whether these variants could alter the subcellular localization of FL C19orf12. HEK293T cells were co-transfected with EGFP-tagged FL C19orf12 (FL-EGFP) and FLAG-tagged FL, ΔC, or P81Tfs*9 constructs. When co-expressed with FL-FLAG, FL-EGFP remained diffuse throughout cytoplasm, with some enriched signals surrounding mitochondria (**Figure 6B**). In contrast, co-expression with either ΔC or P81Tfs*9 resulted in a striking redistribution of FL-EGFP signals toward mitochondria-associated regions (**Figure 6B**). Fluorescence intensity profiles further supported these observations. In cells co-expressing FL-EGFP and FL-FLAG, EGFP signals were detected both adjacent to mitochondrial signals and in regions lacking detectable mitochondrial staining (**Figure 6C**, black arrows). Conversely, in cells co-expressing FL-EGFP with ΔC or P81Tfs*9, EGFP signals were predominantly concentrated at the edges of mitochondrial fluorescence peaks, with markedly reduced signals in regions lacking mitochondrial staining (**Figure 6C**, black arrows).

To further investigate the mitochondrial localization of FL C19orf12, we examined its colocalization with TOMM20, an outer mitochondrial membrane marker. Co-expression with C-terminally truncated C19orf12 variants showed greater colocalization of FL C19orf12 with TOMM20 in the experiments examined (**Figure 6D and Supplementary Figure 5A, B**). In addition, immunogold electron microscopy of cells stably expressing HA-tagged FL C19orf12 revealed immunogold labeling near the mitochondrial outer membrane (**Supplementary Figure 5C**).

Together, these findings suggest that C-terminally truncated variants promote the redistribution of FL C19orf12 toward mitochondria-associated regions. This altered subcellular distribution may contribute to the co-expression-dependent cytotoxicity observed in cells expressing FL and C-terminally truncated C19orf12 variants, potentially through perturbation of mitochondrial function.

## Discussion

In the present study, we established a novel mouse model of autosomal dominant MPAN carrying a heterozygous C-terminal truncation of *C19orf12* (*C19orf12^+/ΔC^*). This model recapitulates several key clinical and neuropathological features of MPAN, including irritability-like behavior, a flattened pelvic appearance, dystonia-like motor abnormalities, axonal spheroids, reduced numbers of TH^+^ neurons, and brain iron accumulation. These phenotypes support the pathogenic relevance of C-terminally truncated *C19orf12* variants and highlight the utility of this model for investigating the mechanisms underlying dominant MPAN.

In addition to early irritability-like behavior and changes in body weight, *C19orf12^+/ΔC^* mice developed progressive, age-dependent phenotypes, including a flattened pelvic appearance and dystonia-like motor abnormalities. Notably, body weight reduction was more apparent in male mice, whereas irritability-like behavior and motor abnormalities were observed in both sexes. Overt motor dysfunction emerged relatively late in our model, becoming apparent at approximately 12 months of age. A similar age-dependent pattern has been reported in other *C19orf12*-deficient animal models. *C19orf12* knockout mice exhibited impaired rotarod performance and beam-walking ability at approximately 9 months of age, whereas *C19orf12*-deficient *Drosophila* displayed abnormal responses to mechanical stimulation as early as 1 day after eclosion, followed by impaired climbing performance at approximately 4 weeks of age ^16,18^. These findings suggest that early neurological or behavioral abnormalities may precede more pronounced motor impairment in *C19orf12*-associated animal models.

The relatively late emergence of overt motor dysfunction in these models contrasts with the predominantly childhood or adolescent onset of clinical MPAN, although adult-onset cases have also been reported ^7,27^. Despite progressive motor abnormalities, *C19orf12^+/ΔC^* mice showed no apparent reduction in survival during the 20-month observation period (**Supplementary Figure 1**). These differences may reflect species-specific patterns of disease progression and the limitations of experimental models in fully reproducing the clinical course of human MPAN.

To investigate the molecular mechanisms underlying dominant MPAN, we examined the effects of C-terminally truncated C19orf12 variants in HEK293T cells. Neither ΔC (amino acids 1–70) nor the patient-derived P81Tfs*9 variant alone reduced cell viability (**Supplementary Figure 3B**). However, co-expression with full-length (FL) C19orf12 enhanced caspase-3 and PARP cleavage compared with FL co-expression controls, and the associated cytotoxicity was alleviated by the pan-caspase inhibitor Q-VD-OPh (**Figure 4**). These findings suggest that the pro-apoptotic effects of C-terminally truncated variants may depend on the presence of FL C19orf12. Consistently, a previous study reported increased susceptibility to apoptosis under rotenone-induced mitochondrial stress in SH-SY5Y cells carrying a heterozygous C19orf12 C-terminal frameshift variant ^11^.

To explore how C-terminally truncated variants influence FL C19orf12, we investigated their protein interactions and effects on FL protein abundance. Our co-immunoprecipitation experiments revealed that FL C19orf12 associates with itself, suggesting that C19orf12 may form homomeric protein complexes. Importantly, both ΔC and P81Tfs*9 retained the ability to associate with FL C19orf12, indicating that the C-terminal region is not essential for their association under the conditions tested. Interestingly, co-expression with C-terminally truncated variants markedly reduced FL protein abundance. Although this observation initially suggested enhanced protein degradation, neither proteasomal inhibition with MG132 nor lysosomal inhibition with bafilomycin A1 restored FL abundance under the conditions examined. Furthermore, the abundance of co-expressed fluorescent reporters was also reduced, suggesting that the decrease in FL protein may not be attributable solely to selective FL degradation. Given the enhanced cytotoxicity observed upon co-expression, cell death may contribute to the reduction in detectable protein abundance. Nevertheless, altered protein synthesis, stability, or degradation cannot be excluded. These findings suggest that C-terminally truncated C19orf12 variants alter the abundance of co-expressed FL C19orf12, although the underlying mechanism remains unresolved.

Our subcellular localization analyses provided additional insights into the potential consequences of FL–mutant association. FL C19orf12 exhibited a predominantly diffuse cytoplasmic distribution, with a subset of signals surrounding mitochondria, whereas both C-terminally truncated variants showed more prominent mitochondria-associated localization. Notably, co-expression with either ΔC or P81Tfs*9 promoted the redistribution of FL C19orf12 toward mitochondria-associated regions. One possible explanation is that C-terminal truncation may expose the central hydrophobic region of C19orf12, thereby increasing the tendency of truncated variants to associate with mitochondria. Through their association with FL C19orf12, these variants may also influence its subcellular distribution. However, the structural basis of this altered localization remains to be established. Interestingly, the redistribution of FL C19orf12 toward mitochondria-associated regions was accompanied by enhanced apoptotic responses, suggesting a potential link between altered C19orf12 localization and cytotoxicity.

Although mitochondrial morphology and function were not directly examined in our co-expression system, previous studies have implicated mitochondrial abnormalities in dominant MPAN pathogenesis. SH-SY5Y cells carrying the same patient-derived C-terminal frameshift variant examined in our study exhibited impaired mitochondrial function, abnormal mitochondrial morphology, and enrichment of apoptosis-related pathways ^11^. Together with our observation that C-terminally truncated C19orf12 promotes the redistribution of full-length (FL) C19orf12 toward mitochondria, these findings suggest two potential, non-mutually exclusive mechanisms underlying dominant MPAN pathogenesis. First, the association of FL C19orf12 with truncated variants may exert a toxic gain-of-function effect, potentially involving mitochondrial dysfunction and activation of the intrinsic apoptotic pathway through mitochondrial outer membrane permeabilization and cytochrome c release. Alternatively, given the proposed roles of C19orf12 in autophagy and mitochondrial quality control ^8,9,12,13^, this association may disrupt normal C19orf12 function, leading to dysregulated autophagy or mitophagy and increased susceptibility to cellular stress. Whether these mechanisms contribute to C19orf12-associated apoptosis remains to be determined.

Collectively, our findings demonstrate that heterozygous C-terminal truncation of C19orf12 leads to neurological abnormalities and MPAN-related neuropathological features in mice, including vacuolization, reduced numbers of TH^+^ neurons, and iron accumulation. At the cellular level, C-terminally truncated C19orf12 associates with full-length C19orf12, alters its mitochondrial localization, and promotes caspase-associated apoptosis upon co-expression. The attenuation of cytotoxicity by Q-VD-OPh suggests that caspase-dependent apoptosis may represent a potential therapeutic target for dominant MPAN. Further studies in disease-relevant neuronal models and *in vivo* systems are needed to establish the contribution of this apoptotic mechanism to neurodegeneration and evaluate the therapeutic potential of caspase inhibition.

## List of abbreviations

MPAN: Mitochondrial membrane protein-associated neurodegeneration
NBIA: neurodegeneration with brain iron accumulation
MAM: mitochondria-associated membranes
ER: endoplasmic reticulum
NMD: nonsense-mediated mRNA decay
sgRNA: single-guide RNA
ssODN: single-stranded oligodeoxynucleotide
WT: wild-type
IACUC: Institutional Animal Care and Use Committee
PBS: phosphate-buffered saline
PFA: paraformaldehyde
H&E: Hematoxylin and Eosin
IHC: immunohistochemical
TH: tyrosine hydroxylase
Co-IP: co-immunoprecipitation
SN: substantia nigra
SNc: substantia nigra pars compacta
VTA: ventral tegmental area
TM: transmembrane
FL: full-length
ΔN: N-terminal deletion
ΔTM: Transmembrane domain deletion
ΔC: C-terminal truncation

## Ethics approval and consent to participate

The animal study was approved by the Institutional Animal Care and Use Committee (IACUC) of National Taiwan University College of Medicine (Protocol No. 20220524 and 20230531). For human subjects, all protocols were approved by the Institutional Review Board (IRB) of National Taiwan University Hospital (Protocol No. 202402007RINB), and informed consent was obtained from all participants prior to their involvement in the study.

## Consent for publication

Not applicable

## Availability of data and materials

The datasets used and/or analyzed during the current study are available from the corresponding author on reasonable request.

## Authors’ contributions

HW conceived the study, performed experiments, analyzed the data, and drafted the manuscript. ISY contributed to the generation and establishment of the mouse models. SYZ assisted with the hindlimb clasping assays. CHL provided the related clinical information. YTC supervised the study and provided critical guidance throughout the project. All authors read and approved the final manuscript.

## Acknowledgements

We thank the Transgenic Mouse Model Core Facility of the National Core Facility for Biopharmaceuticals, National Science and Technology Council, Taiwan, and the Gene Knockout Mouse Core Laboratory of the National Taiwan University Center of Genomic and Precision Medicine (A4 Core Facility) for generating the mouse models. We also acknowledge the Taiwan Mouse Clinic, Academia Sinica, and the Taiwan Animal Consortium (A12 Core Facility) for their assistance with body weight measurements and modified-SHIRPA assessments.

We thank the Imaging Core at the First Core Laboratory, National Taiwan University College of Medicine, for providing access to microscopy facilities for immunofluorescence imaging; the Flow Cytometric Analyzing and Sorting Core of the First Core Laboratory, National Taiwan University College of Medicine, for flow cytometry services; and the Microscopy Core Facility, Department of Medical Research, National Taiwan University Hospital, for providing microscopy facilities for live-cell imaging. We also acknowledge the Imaging Core Facility at Academia Sinica for transmission electron microscopy (TEM) sample preparation and imaging.

HW received scholarship support from the Genome and Systems Biology Degree Program (National Taiwan University and Academia Sinica) and the Taiwan Foundation for Rare Disorders.

