## Supplemental Figures for "C-Terminally Truncated C19orf12 Drives Neurodegenerative Phenotypes and Apoptotic Signaling in Dominant MPAN Models"

[*] Correspondence:
You-Tzung Chen
youtzungchen@ntu.edu.tw

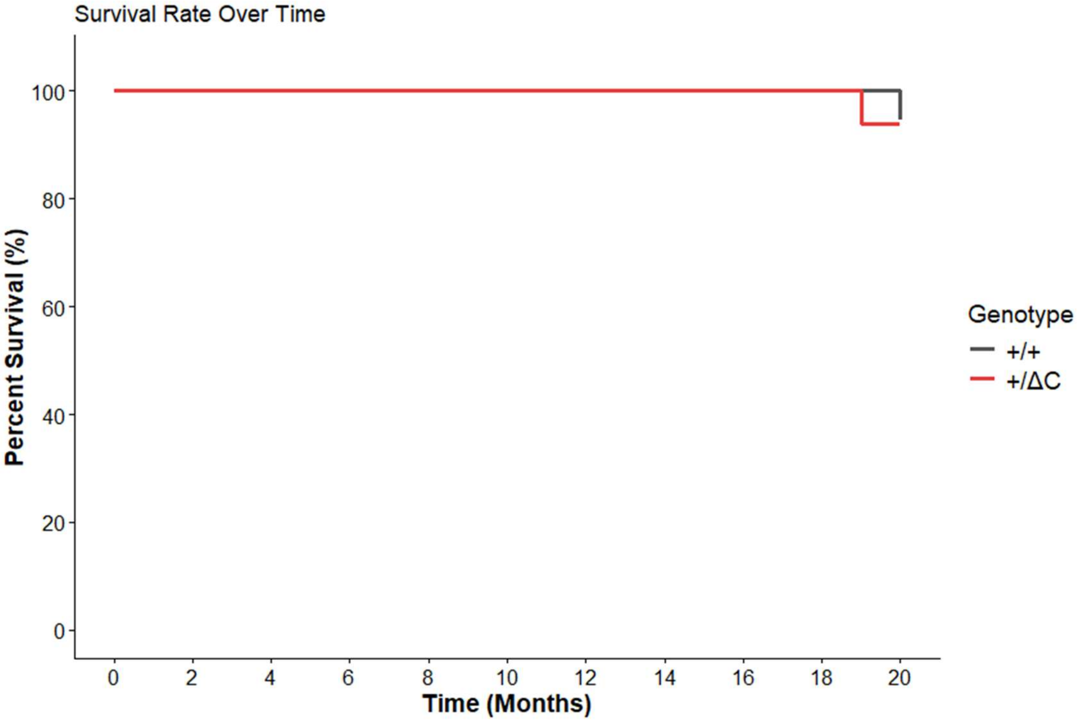


**Supplementary Figure 1. Kaplan–Meier survival analysis of C19orf12+/ΔC mice.**

Kaplan–Meier survival curves of wild-type ($C19orf12^{+/+}$) and heterozygous $C19orf12^{+/\Delta C}$ mice monitored for up to 20 months. Both male and female mice were included ($C19orf12^{+/+}$, n = 18; $C19orf12^{+/\Delta C}$, n = 16).

**A**

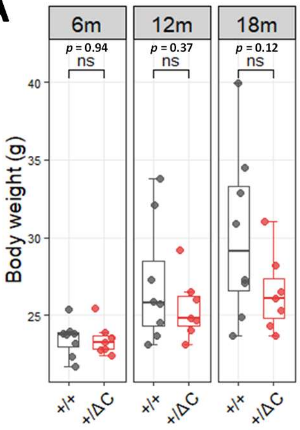


**B**

| Age | Genotype (#mice) | Irritability % (Struggle during spine restraint) | Flattened pelvic % | | |
| --- | --- | --- | --- | --- | --- |
| | | | Normal | Barely touches | Markedly flattened |
| 6m | +/+ | 0 | 100 | 0 | 0 |
| | +/ΔC | 100 | 100 | 0 | 0 |
| 12m | +/+ | 0 | 100 | 0 | 0 |
| | +/ΔC | 100 | 71 | 29 | 0 |
| 18m | +/+ | 0 | 100 | 0 | 0 |
| | +/ΔC | 100 | 43 | 43 | 14 |

+/ΔC (12m), Barely touches

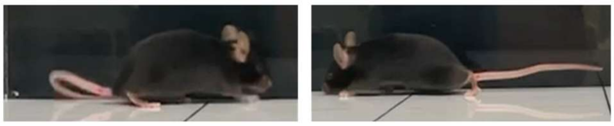

**C**

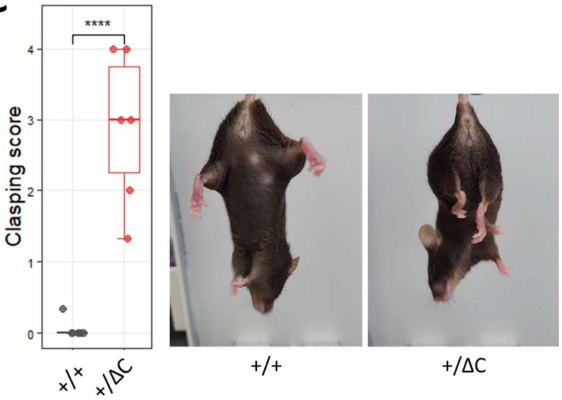


**Supplementary Figure 2. Age-dependent phenotypic abnormalities in female $C19orf12^{+/\Delta C}$ mice.**

(A) Body weights of female wild-type ($C19orf12^{+/+}$) and heterozygous $C19orf12^{+/\Delta C}$ mice at 6, 12, and 18 months of age.

(B) Selected findings from the modified-SHIRPA assessment, highlighting irritability-like behavior and pelvic positioning in female $C19orf12^{+/\Delta C}$ mice. The table presents the percentage of mice exhibiting different behavioral and pelvic-position phenotypes at the indicated ages. Numbers in parentheses indicate sample sizes. Representative images illustrate the observed pelvic-position abnormalities.

(C) Hindlimb clasping scores of female $C19orf12^{+/+}$ and $C19orf12^{+/\Delta C}$ mice at 18 - 20 months of age, with representative images illustrating hindlimb clasping phenotypes.
Sample sizes ($C19orf12^{+/+}$, $C19orf12^{+/\Delta C}$): (A, B) 8, 7; (C) 7, 6.

Statistical comparisons between genotypes at each age were performed using two-tailed

Student's t-tests. $*p < 0.05$, $**p < 0.01$; ns, not significant. 6m, 6 months; 12m, 12 months; 18m, 18 months.

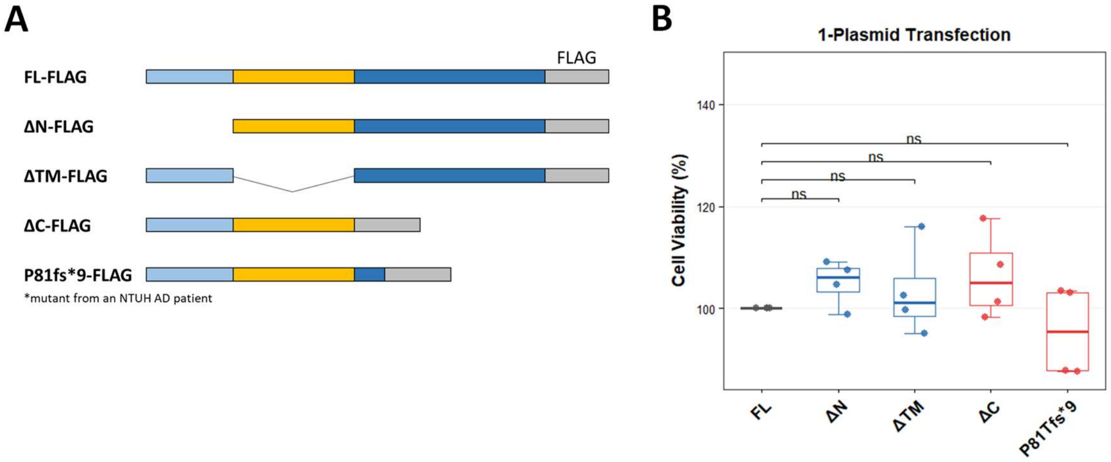


**Supplementary Figure 3. Effects of individual C19orf12 variants on HEK293T cell viability.**

(A) Schematic representation of full-length (FL) C19orf12 and its truncated variants (ΔN, ΔTM, ΔC, and P81Tfs*9), fused to a FLAG tag.

(B) Cell viability of HEK293T cells individually transfected with FL C19orf12 or the indicated variants, assessed using the CCK-8 assay ($n = 4$). Cell viability was normalized to the FL condition, which was set to 100%.

Statistical analyses were performed using one-way ANOVA followed by Dunnett’s multiple comparisons test against FL. ns, not significant.

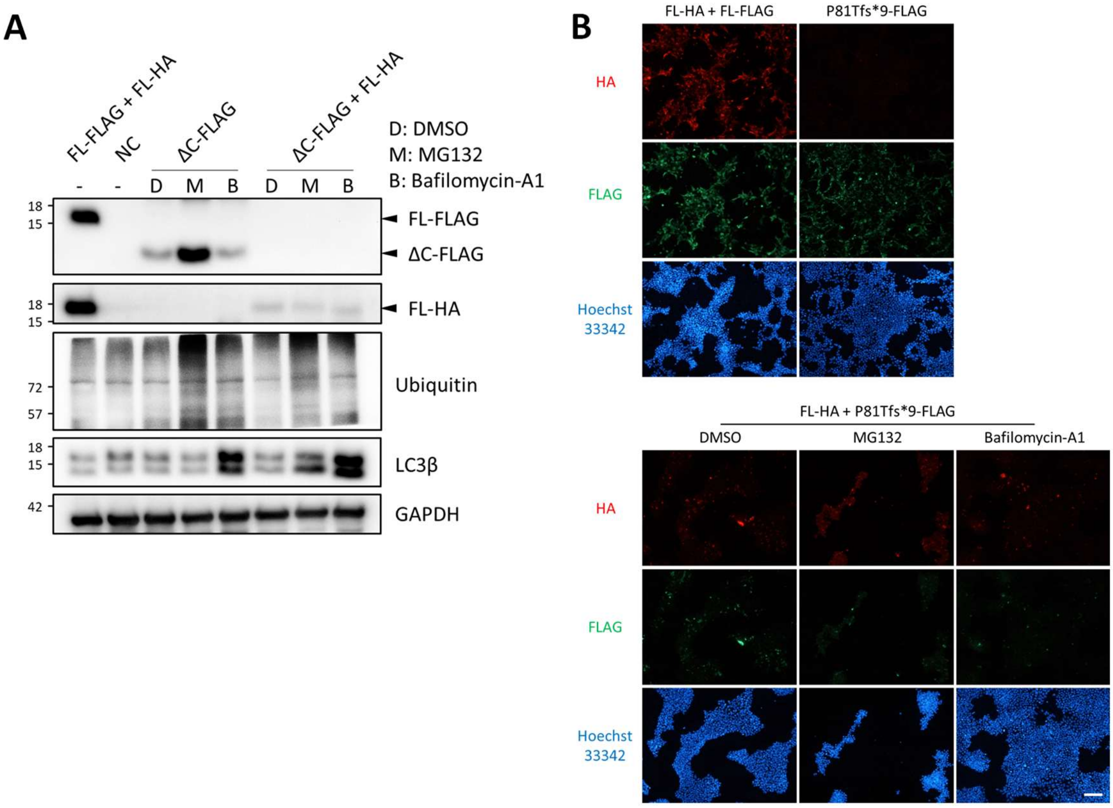


**Supplementary Figure 4. Proteasomal and Lysosomal Inhibition Fail to Restore C19orf12 Protein Abundance Under the Conditions Tested.**

(A) HEK293T cells co-expressing HA-tagged full-length (FL) C19orf12 and FLAG-tagged ΔC were treated with the proteasome inhibitor MG132 (1 μM) or the autophagy inhibitor bafilomycin A1 (5 nM) for 24 h, beginning 24 h after transfection. FL and truncated C19orf12 protein levels were examined by Western blotting using anti-HA and anti-FLAG antibodies, respectively. Ubiquitinated proteins and LC3β were analyzed to assess the effects of proteasomal and autophagic inhibition, respectively.

(B) Representative immunofluorescence images of HEK293T cells co-expressing FL-HA and P81Tfs*9-FLAG, using the same treatment conditions as in (A). Cells were stained for HA (red), FLAG (green), and nuclei (Hoechst 33342, blue) to examine the cellular distribution of C19orf12 proteins following proteasomal or autophagic inhibition. Scale bar, 100 μm.

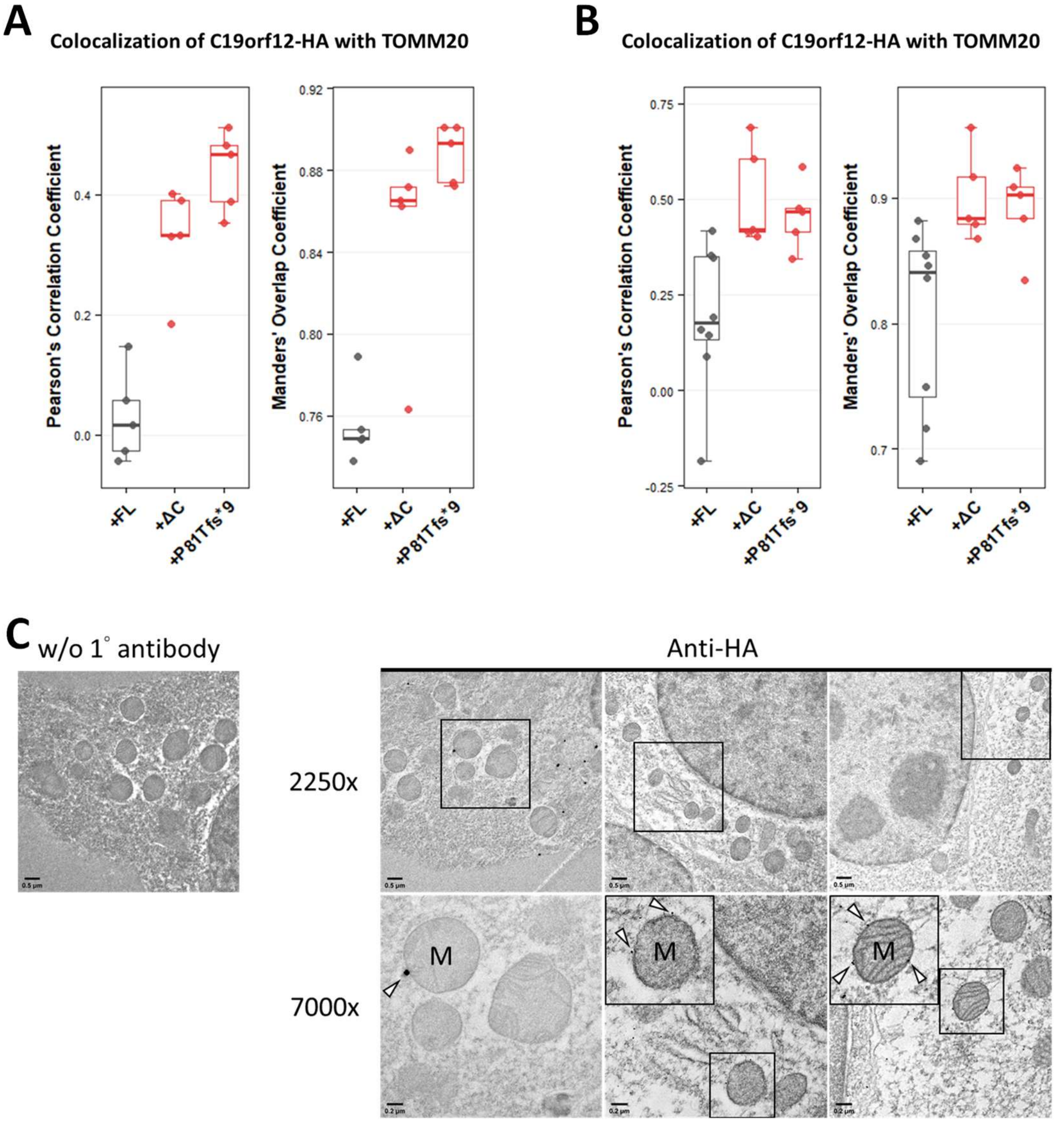


**Supplementary Figure 5. Subcellular localization of C19orf12.**

(A, B) Colocalization analysis of HA-tagged full-length (FL) C19orf12 with the outer mitochondrial membrane marker TOMM20 in cells co-expressing FL-HA with FL-FLAG, ΔC-FLAG, or P81Tfs*9-FLAG. Pearson’s correlation coefficient and Manders’ overlap coefficient were calculated in two independent experiments, shown separately in (A) and (B).

(C) Representative immunogold transmission electron microscopy images of SH-SY5Y cells stably expressing HA-tagged C19orf12 following lentiviral transduction. Samples were prepared by high-pressure freezing and pre-embedding immunogold labeling using an anti-HA primary antibody and a gold-conjugated secondary antibody. Ultrathin sections were 90 nm thick. Images were captured by FEI Tecnai G2 F20 S-TWIN. The left panel shows a negative control without the primary antibody. Upper and lower panels show images acquired at 2,250× and 7,000× magnification, respectively. Arrowheads indicate immunogold particles near mitochondrial outer membranes. M, mitochondria. Scale bars, 0.5 μm (upper panels) and 0.2 μm (lower panels).
